# Neural speech tracking across adulthood: Effects of background noise and associations with auditory and cognitive abilities

**DOI:** 10.64898/2026.12.12.773544

**Authors:** Ezgi Ay, Mert Huviyetli, Gizem Güner, Simge Aykan

## Abstract

Neural speech tracking (NST) reflects how ongoing neural activity follows specific features of continuous speech. Previous studies show that cortical tracking of the speech envelope can increase with advancing age and under challenging listening conditions. However, the relationship between these changes in NST and individual auditory and cognitive abilities remains poorly understood. This study examined the effects of background noise on NST and its associations with auditory and cognitive abilities in 62 adults aged 21–76 years, divided into young, middle-aged, and older groups. EEG was recorded during continuous speech listening in clear and noise conditions, using individually adjusted signal-to-noise ratios for comparable speech intelligibility in noise. NST was assessed using forward modeling (temporal response functions (TRFs) and EEG prediction accuracy) and backward modeling (speech envelope reconstruction accuracy). Hearing sensitivity, speech-in-noise performance, and temporal and spectral auditory processing were assessed alongside cognitive measures of working memory, inhibitory control, and cognitive flexibility. NST increased with age across all measures. Noise increased P2–N1 TRF amplitudes across all age groups, whereas P1–N1 amplitudes remained unchanged. EEG prediction and envelope reconstruction accuracy increased in noise among middle-aged and older adults, but not younger adults. After age adjustment, better psychoacoustic performance was associated with larger TRF amplitudes and higher EEG prediction accuracy, whereas hearing thresholds, speech-in-noise performance, and cognitive abilities showed no significant associations with NST. These associations did not differ significantly between conditions. These findings highlight age- and measure-dependent noise effects on NST and the importance of psychoacoustic abilities in NST interpretation.

## 1. Introduction

During listening, neural activity tracks specific features of the speech, a phenomenon commonly referred to as neural speech tracking (NST) (Brodbeck & Simon, 2020). Unlike traditional neurophysiological measurements that assess auditory processing using short, repetitive stimuli, such as tones, vowels, words, and sentences, NST can be investigated using more naturalistic, continuous speech. This allows speech processing to be examined under more ecologically relevant conditions that better reflect everyday listening (Gillis, Van Canneyt, et al., 2022; Ratelle & Tremblay, 2025). Specifically, this approach is based on characterizing the relationship between ongoing brain activity and the continuously changing properties of speech. Among these properties, the speech envelope is of particular interest because it carries crucial acoustic information for speech comprehension (Giraud & Poeppel, 2012; Peelle & Davis, 2012; Shamma & Lorenzi, 2013). In this regard, numerous studies have investigated how neural tracking of the speech envelope is influenced by factors such as age, hearing ability, attention, and background noise (Drennan & Lalor, 2019; Etard & Reichenbach, 2019; Kösem et al., 2023; Vanthornhout et al., 2018).

The effects of background noise on NST are particularly important for understanding how the brain processes speech under challenging listening conditions (An et al., 2023; Herrmann, 2024; Panela et al., 2024). Several studies have reported stronger NST with increasing speech intelligibility (Decruy et al., 2020; Decruy et al., 2019; Etard & Reichenbach, 2019; Vanthornhout et al., 2018). However, recent findings suggest that the relationship between background noise levels, speech intelligibility, and NST may be nonlinear (Hauswald et al., 2022; He et al., 2025; Herrmann, 2024; Lesenfants et al., 2019; Yasmin et al., 2023). Specifically, NST tends to increase at moderate signal-to-noise ratios (SNRs), where speech is challenging to understand but remains intelligible, and decrease at both lower and higher SNRs, associated with lower and higher speech intelligibility, respectively. This increase under moderately challenging listening conditions is thought to reflect greater attentional effort or increased recruitment of cognitive control processes. (Das et al., 2018; Lesenfants et al., 2019). Conversely, reduced NST at both ends of the SNR range may reflect decreased attentional effort when speech intelligibility approaches ceiling levels, and a tendency for listeners to “give up” when speech becomes too difficult to understand (He et al., 2025; Herrmann & Ryan, 2024; Yasmin et al., 2023).

However, the difficulty associated with a given listening condition depends not only on the SNR but also on individual listener characteristics. These characteristics include auditory and cognitive abilities, which contribute to different aspects of speech perception, especially under challenging listening conditions (Benzaquén et al., 2025; Dryden et al., 2017; Füllgrabe et al., 2015; Gordon-Salant & Cole, 2016). Specifically, auditory abilities, such as temporal and spectral processing, support the encoding and analysis of acoustic features of speech (Moore, 2008a), whereas cognitive abilities, including working memory, attention, and inhibitory control, support the selection, maintenance, and integration of target speech and the suppression of competing sounds (Füllgrabe et al., 2015; Peelle & Wingfield, 2022; Shinn-Cunningham & Best, 2008). The contribution of these abilities to speech perception becomes particularly relevant in the context of aging, as age-related declines in auditory and cognitive functioning may increase the difficulty of understanding speech. For example, older adults may require more favorable SNRs than younger adults to achieve comparable speech intelligibility and may experience greater attentional effort even at similar levels of intelligibility (Gosselin & Gagné, 2011; McGarrigle et al., 2021).

Previous studies have frequently reported enhanced NST in older adults compared with younger adults (Decruy et al., 2019; Herrmann, 2025; Karunathilake et al., 2023; Presacco et al., 2016b). Several mechanisms have been proposed to explain this age-related enhancement, including alterations in the excitation-inhibition balance in response to reduced peripheral auditory input, less efficient and more redundant neural processing associated with reduced cortical connectivity, and greater recruitment of top-down resources to support speech processing as auditory processing becomes less efficient with age (Decruy et al., 2019; Herrmann, 2025; Karunathilake et al., 2023; Presacco et al., 2016b). The latter mechanism raises the possibility that age-related changes in auditory and cognitive abilities contribute to the enhanced NST observed in older adults. However, whether individual differences in auditory and cognitive abilities are associated with NST independently of chronological age remains unclear.

In this context, the present study aimed to examine whether auditory and cognitive abilities help explain individual differences in NST across adulthood. To address this question, NST was examined in young, middle-aged, and older adults using continuous speech presented under clear and noise conditions. In the noise condition, individually adjusted SNRs were used to keep speech intelligibility at similar levels across listeners, allowing the relationships between auditory and cognitive abilities and NST to be examined under more comparable listening conditions. NST was assessed using both forward and backward linear modelling (Crosse et al., 2016; Crosse et al., 2021). Forward modelling was used to estimate temporal response functions (TRFs) and EEG prediction accuracy, whereas backward modelling was used to assess stimulus reconstruction accuracy. Overall, the study aimed to provide a more comprehensive understanding of how auditory and cognitive abilities relate to individual variability in NST across adulthood and listening conditions.

## 2. Materials and methods

### 2.1. Participants

Seventy adults aged 18–80 years were initially recruited for the study. The inclusion criteria were hearing thresholds of ≤ 30 dB HL at 250-2000 Hz and ≤ 40 dB HL at 4000 Hz in at least one ear, and a Montreal Cognitive Assessment (MoCA) score of ≥ 21. Seven participants were excluded due to hearing thresholds exceeding these limits (n = 4) or MoCA scores below 21 (n = 3).

A total of 63 participants were included in the study (mean age = 45.8 ± 17.5 years; range: 21-76 years; 42 women, 21 men). Participants were divided into three age groups: 22 young adults (mean age = 25.8 ± 3.4 years; range: 21-31 years; 15 women, 7 men), 21 middle-aged adults (mean age = 46.9 ± 6.9 years; range: 35-58 years; 15 women, 6 men), and 20 older adults (mean age = 66.7 ± 3.9 years; range: 61–76 years; 12 women, 8 men) (Fig. 1A). One participant in the young group was excluded from EEG analyses due to a technical issue during recording, resulting in a final sample of 62 participants for these analyses. All participants were native Turkish speakers without a history of neurological disorders or hearing aid use. The study was approved by the Ankara University Faculty of Medicine Human Research Ethics Committee (Approval No: İ10-769-24, Date: 21 November 2024), and all participants provided written informed consent. The entire experimental session lasted approximately 3 hours. An overview of the study protocol is presented in Fig. 2.

### 2.2. Pure-Tone Audiometry

Pure-tone audiometry was performed in a soundproof room using an AD528 diagnostic audiometer (Interacoustics, Denmark) and DD45 supra-aural headphones (RadioEar, Denmark). Air-conduction thresholds were measured bilaterally from 125 to 8000 Hz. Pure-tone averages (PTAs) were calculated for each ear by averaging hearing thresholds from 250 to 4000 Hz (British Society of Audiology, 2018). PTAs did not differ significantly between ears in any age group (all *p* > .05). Better-ear pure-tone averages (PTA_better_) differed significantly across age groups (Kruskal–Wallis H(2) = 40.38, *p* < .001, ε² = 0.640). Post hoc comparisons revealed significant differences between all three groups (young vs. middle-aged: *z* = 3.28, *p* = 0.003; young vs. older: *z* = 6.35, *p* < 0.001; middle-aged vs. older: *z* = 3.08, *p* = 0.006). Hearing thresholds were relatively similar across groups up to 2000 Hz, whereas group differences became more apparent at higher frequencies, particularly in the older group, as would be expected. Individual and group-level hearing thresholds for the better ear are shown in Fig. 1B and 1C.

**Fig. 1.**
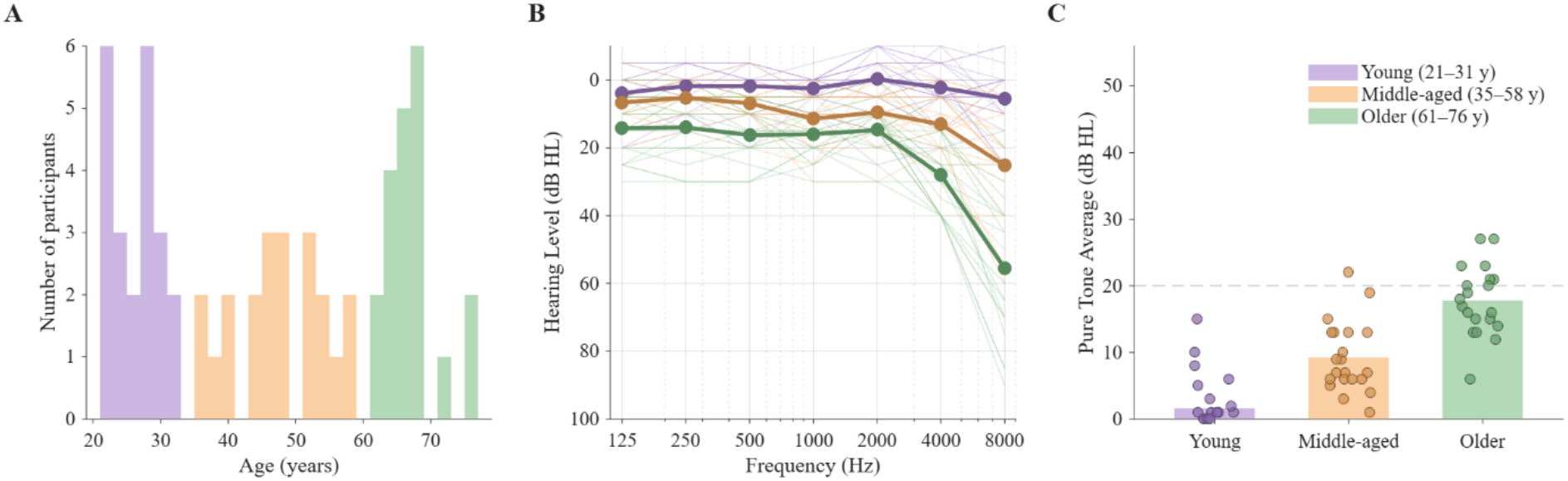
Age distribution and hearing characteristics of participants. **A.** Age distribution of participants in the young (21–31 years), middle-aged (35–58 years), and older (61–76 years) groups. **B.** Individual better-ear pure-tone audiograms (thin lines) and group mean hearing thresholds across frequencies (thick lines). **C.** Better-ear pure-tone average (PTA_better_) for each age group. Circles represent individual values, and bars indicate group means.

**Fig. 2.**
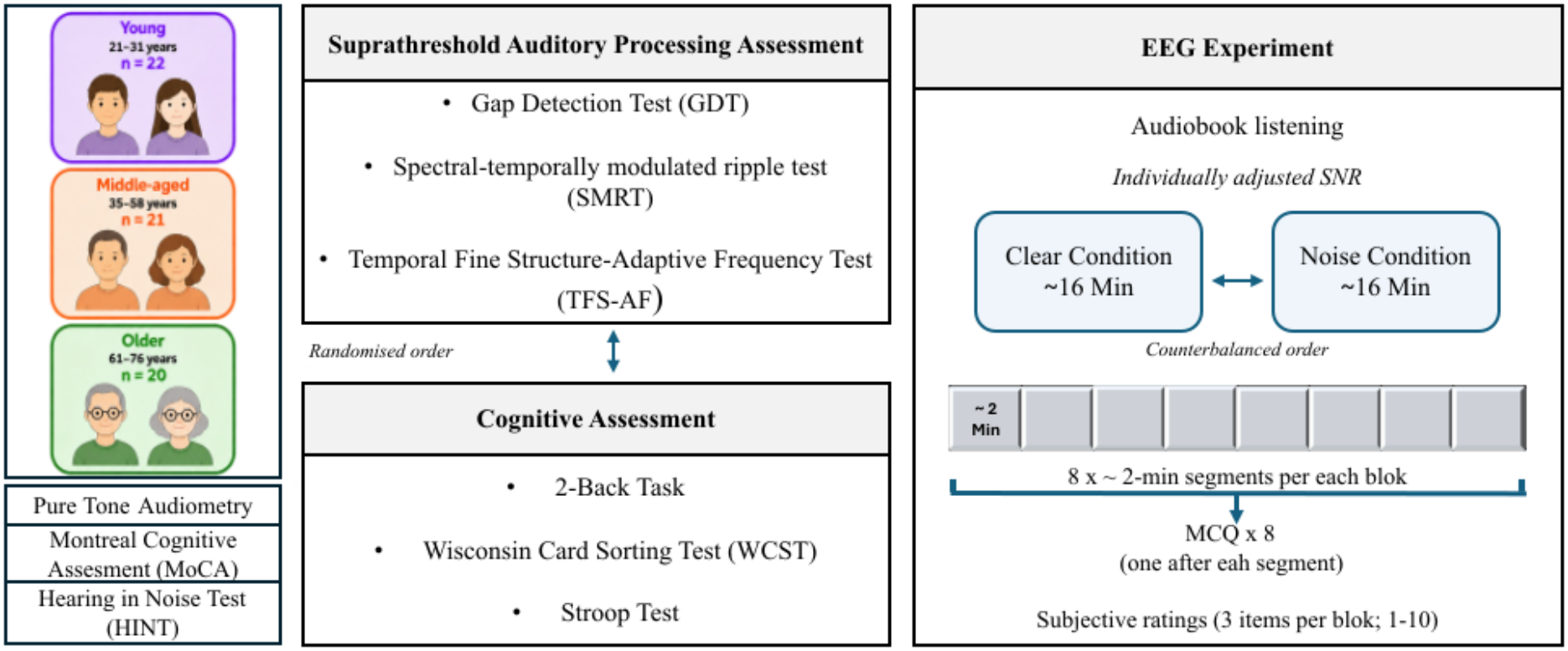
Overview of the study protocol. The protocol included hearing and cognitive assessments followed by an EEG experiment under clear and noise conditions. Listening condition orders were counterbalanced. MCQ: multiple-choice question.

### 2.3. Hearing In Noise Test (HINT)

Speech understanding in noise was assessed using the Turkish version of the Hearing in Noise Test (HINT)(Cekic & Sennaroglu, 2008). Participants completed the test in a quiet room using Sennheiser HD 620S headphones (Sennheiser, Germany) connected to a Rubix22 audio interface (Roland, Japan). The test uses lists of 20 short, syntactically simple sentences, each containing two to five words. Participants listened to sentences presented in speech-shaped background noise and repeated them aloud, with a response considered correct only if all words were repeated accurately.

The noise-front condition was used, with both speech and noise perceived as coming from the front. The noise level was fixed at 65 dB(A), while the software adaptively adjusted the speech level based on the participant’s responses. The speech level decreased after a correct response and increased after an incorrect response, with an initial step size of 4 dB and a final step size of 2 dB. The HINT threshold was defined as the SNR corresponding to 50% correct sentence recognition. The test was administered twice, and the two HINT thresholds were averaged. If the two thresholds differed by more than 3 dB, a third run was performed, and the mean of the two lowest thresholds was used. The resulting HINT threshold was used to determine the subject-specific SNRs for the noise condition during EEG recording.

### 2.4. Suprathreshold Auditory Processing Assessment

Suprathreshold auditory processing tests were selected to assess temporal and spectral auditory processing abilities involved in speech perception (Moore, 2008a). These tests included the Gap Detection Test (GDT) to assess temporal resolution, the spectro-temporally modulated ripple test (SMRT) to assess spectrotemporal modulation sensitivity, and the Temporal Fine Structure-Adaptive Frequency Test (TFS-AF) to assess sensitivity to temporal fine structure cues. The procedures for each test are described below. All tests were conducted in a quiet room using a laptop connected to a Roland Rubix22 audio interface (Roland, Japan) and Sennheiser HD 620S headphones (Sennheiser, Germany).

#### 2.4.1. Gap Detection Test (GDT)

Speech perception involves the ability to distinguish temporal cues, such as rapid amplitude modulations, the duration of speech segments and silent intervals (Vermeire et al., 2016). The GDT was used to measure the shortest silent gap participants could detect within a noise stimulus. This test used a three-alternative forced-choice paradigm. On each trial, three 500-ms broadband noise stimuli were presented, one containing a silent gap randomly positioned between 100 and 400 ms after stimulus onset. Participants were asked to identify the stimulus containing the gap. Gap duration was adaptively varied from an initial value of 15 ms using a two-down, one-up procedure. The step factor was 1.4 for the first four reversals and 1.2 thereafter. The test continued for 12 reversals, and the mean gap duration of the final four reversals was taken as the gap detection threshold. Lower thresholds indicated better gap detection performance.

#### 2.4.2. Spectral-Temporally Modulated Ripple Test (SMRT)

The ability to distinguish sounds based on differences in their frequency spectra is important for discriminating speech sounds and understanding speech in noisy environments. This ability was assessed using the SMRT (Aronoff & Landsberger, 2013). This test used spectrally rippled stimuli (i.e., amplitude modulated in the frequency domain) characterized by the number of spectral ripples per octave (RPO). Using a three-alternative forced-choice paradigm, participants were presented with three 500-ms stimuli on each trial and asked to identify the target stimulus that differed from the two reference stimuli. The reference stimuli had a fixed ripple density of 20 RPO, whereas the target started at 0.5 RPO and was adaptively varied in 0.2-RPO steps using a one-up, one-down procedure. The test ended after 10 reversals, and the SMRT threshold was determined by averaging the RPO values at the final six reversals. Higher thresholds indicated better test performance.

#### 2.4.3. Temporal Fine Structure–Adaptive Frequency Test (TFS-AF)

Temporal fine structure (TFS) refers to the rapid oscillations in a sound waveform (Moore, 2008b). Sensitivity to TFS may contribute to speech perception in background noise by facilitating the separation of speech from competing sounds (Füllgrabe et al., 2017). Binaural TFS sensitivity was assessed using the TFS-AF test, which measures the highest frequency at which listeners can discriminate interaural phase differences (IPDs). The TFS-AF test was implemented using the PSYCHOACOUSTICS software package (Sęk & Moore, 2021). The test used a two-interval, two-alternative forced-choice procedure. On each trial, two consecutive intervals were presented, separated by 500 ms. Each interval contained four consecutive 400-ms pure tones of the same frequency, separated by 100-ms gaps. In one interval, the IPD of all tones was 0°, whereas in the other, the first and third tones had a 0° IPD and the second and fourth had a 180° IPD. Participants were asked to identify the interval containing the sequence of tones that appeared to move within the head. Starting at 200 Hz, tone frequency was adaptively varied using a two-up, one-down procedure, with step factors of 1.4 until the first reversal, 1.2 until the second reversal, and 1.1 thereafter. The test ended after eight reversals, and the TFS-AF threshold was calculated as the geometric mean of the frequencies at the final six reversals. Higher thresholds indicated better binaural TFS sensitivity.

### 2.5. Cognitive Assessment

Cognitive tests were selected to assess working memory, cognitive flexibility, and inhibitory control, which support speech comprehension, particularly under challenging listening conditions (Dryden et al., 2017; Eckert et al., 2024). The 2-back task assessed working memory, the Wisconsin Card Sorting Test (WCST) assessed cognitive flexibility, and the Stroop test assessed inhibitory control.

The procedures for each test are described below. All cognitive tests were administered using a laptop in a quiet room. The order of the suprathreshold auditory processing and cognitive assessments was randomised across participants.

#### 2.5.1. 2-Back Task

Working memory supports speech comprehension by maintaining and integrating information as speech unfolds (Gordon-Salant & Cole, 2016). Working memory was assessed using a spatial 2-back task. On each trial, a square appeared for 1 s at one of eight possible locations on the screen, followed by a fixation cross for 1 s. Participants were instructed to click the mouse when the square appeared in the same location as two trials earlier. The task consisted of a 20-trial practice block with four target trials and a 60-trial test block with 12 target trials. Feedback was provided during practice only. Performance was quantified using the sensitivity index (d′), calculated as the difference between the z-transformed hit and false-alarm rates. Higher d′ values indicated better working memory performance.

#### 2.5.2. Wisconsin Card Sorting Test (WCST)

Cognitive flexibility, including set-shifting abilities, and performance monitoring have been associated with speech recognition in noise (Eckert et al., 2024). These functions were evaluated using a computerised task based on the WCST paradigm (Grant & Berg, 1948). Four reference cards differing in colour, shape, and number were displayed on the laptop screen. On each trial, participants were asked to match a target card to one of the reference cards based on one of three possible sorting rules: colour, shape, or number. The sorting rule was not provided in advance; instead, participants had to determine the rule using “correct” or “incorrect” feedback given after each response. After 10 consecutive correct responses, the sorting rule changed without warning. Participants then had to determine the new rule using the same feedback procedure. The task ended after six categories were completed or a maximum of 128 trials. Performance was quantified using the percentage of perseverative errors (Heaton, 1993). Perseverative errors reflected responses in which participants continued to apply the previous sorting rule despite feedback indicating that the rule had changed. Higher perseverative error percentages indicated poorer cognitive flexibility.

#### 2.5.3. Stroop Test

Understanding speech in noisy environments requires listeners to focus on relevant speech information while suppressing interference from competing sounds. This ability was assessed using a computerised colour-word Stroop task (Stroop, 1935). The colour words red, green, blue, and yellow were displayed in different colours. In congruent trials, the colour matched the word (e.g., the word “red” written in red), whereas in incongruent trials, the colour conflicted with the word (e.g., the word “red” written in blue). Participants were instructed to identify the colour of each word while ignoring its meaning. Responses were made using four keyboard keys labelled with the corresponding colours. A maximum response time of 3 s was allowed for each trial. The task included 60 congruent and 60 incongruent trials. The Stroop effect was calculated as the difference in mean reaction time between incongruent and congruent trials, with larger values indicating poorer inhibitory control.

### 2.6. EEG Experiment

#### 2.6.1. Story Materials and Procedures

Participants listened to excerpts from the Turkish audiobook version of The Little Prince (*Küçük Prens*) by Antoine de Saint-Exupéry, narrated by a male native speaker. Two 16-min blocks were selected from the audiobook, each containing a coherent section of the narrative. One block was presented without background noise (clear condition), whereas the other was presented with speech-shaped background noise (noise condition). In the noise condition, SNR levels were individually adjusted based on each participant’s HINT threshold. The assignment of story blocks to listening conditions was counterbalanced across participants to minimise potential story-content and order effects.

Each block was divided into eight approximately 2-min segments (range: 114-126 s). After each segment, participants answered a three-alternative multiple-choice question about the content of the preceding story segment. The questions were used to maintain participants’ attention throughout the listening task. Responses were made by selecting one of the three options using the keyboard. Participants received feedback on the screen indicating whether their response was correct or incorrect. Participants’ responses were recorded for subsequent analysis.

Stimuli were presented binaurally using RadioEar IP30 insert earphones (RadioEar, USA) via Psychtoolbox in MATLAB (R2026a; MathWorks, USA). Presentation levels were calibrated before data collection and fixed to provide an overall level of approximately 65 dB(A) LAeq. In the noise condition, the level of the speech-shaped noise was adjusted relative to the RMS amplitude of each speech segment to achieve the individually determined SNR.

After completing both listening blocks, participants were asked to rate their listening experience in each condition using three statements: “The story was completely intelligible”, “I could easily focus on the story”, and “Listening to the story was effortful”. Each statement was rated separately for the clear and noise conditions on a scale from 0 (strongly disagree) to 10 (strongly agree).

#### 2.6.2. EEG Recording and Preprocessing

EEG signals were recorded from 64 channels using two 32-channel BrainAmp DC amplifiers and BrainVision Recorder software (Brain Products GmbH, Germany) at a sampling rate of 1000 Hz. Ag/AgCl electrodes were mounted in a plastic cap (EasyCap M1), with electrode holders positioned according to the 10–20 system. The reference electrodes were placed on the left and right earlobes (A1 and A2).

EEG preprocessing was performed in MATLAB (R2026a; MathWorks, USA) using the FieldTrip toolbox (Oostenveld et al., 2011). First, the EEG signals were high-pass filtered at 0.5 Hz using a zero-phase finite impulse response (FIR) filter to remove slow drifts. Ocular artifacts, including eye blinks and eye movements, were then removed using a multi-channel Wiener filter (MWF; Somers et al., 2018). Following artifact removal, the EEG signals were re-referenced to the average of the 64 channels, band-pass filtered between 1 and 8 Hz using a zero-phase FIR filter, and downsampled to 128 Hz.

#### 2.6.3. Speech Envelope Extraction

For speech envelope extraction, all audio files were first converted to mono. The audio signals were then processed through a peripheral auditory model using a gammatone filterbank implemented in the Auditory Modeling Toolbox (AMT, version 1.6.0; Majdak et al., 2022). The filterbank consisted of 28 gammatone filters with center frequencies distributed on the equivalent rectangular bandwidth (ERB) scale between 50 and 5000 Hz. Each sub-band signal was compressed using a power of 0.6, and the resulting envelopes were averaged to obtain the broadband speech envelope. The extracted envelope was downsampled to 256 Hz, band-pass filtered between 1 and 8 Hz using a fourth-order, zero-phase Butterworth filter, and subsequently downsampled to 128 Hz to match the EEG sampling rate. The resulting speech envelope was z-score normalized.

### 2.7. NST Analysis

NST analyses were performed using both forward and backward linear modelling approaches (Crosse et al., 2016; Crosse et al., 2021). The forward model was used to calculate temporal response functions (TRFs) and EEG prediction accuracy, and the backward model to calculate speech envelope reconstruction accuracy. Time-shifted versions of the speech envelope (forward) or EEG signals (backward) were used as inputs over a time-lag window of -100 to 400 ms. Model weights were estimated using ridge regression (λ = max(XᵀX)), and results were confirmed using cross-validated λ in the mTRF-Toolbox (Crosse et al., 2016). Model performance was evaluated separately for each listening condition using leave-one-block-out cross-validation. In each iteration, one of the eight 2-min story segments was used for testing and the remaining seven for training, resulting in eight iterations per condition.

#### 2.7.1. Backward Model

In the backward model, decoder weights were estimated from the training data to reconstruct the speech envelope from EEG signals. These weights were then applied to the test segment to obtain the reconstructed speech envelope. Reconstruction accuracy was calculated for each test segment using the Pearson correlation coefficient between the reconstructed and actual speech envelopes. The correlation coefficients were then averaged across the eight test segments to obtain the mean reconstruction accuracy for each participant.

#### 2.7.2. Forward Model

In the forward model, TRF weights were estimated for each EEG channel using the training data. The estimated TRFs were then applied to predict EEG responses in the test segment. Prediction accuracy was calculated separately for each channel using the Pearson correlation coefficient between the predicted and actual EEG signals. The TRF weights and channel-specific prediction accuracy values were averaged across the eight folds to obtain a mean TRF and prediction accuracy for each channel.

TRF waveforms were visualized over time using a cluster of electrodes representing the frontocentral region (FC1, FCz, FC2, C2, Cz, C1). The TRFs of these electrodes were averaged for each participant and listening condition. To characterize the P1, N1, and P2 components, the maximum amplitude within 20-100 ms was identified for P1, the minimum amplitude within 100–180 ms for N1, and the maximum amplitude within 160-250 ms for P2. The amplitude of each component was then calculated as the mean amplitude within a ±10 ms window centered on its peak latency. P1 minus N1 and P2 minus N1 amplitude differences were used in statistical analyses to reduce the influence of overall shifts in TRF amplitude.

### 2.8. Statistical Analysis

Statistical analyses were performed using MATLAB (R2026a; MathWorks, USA) and IBM SPSS Statistics (version 31.0; IBM Corp., USA). Differences between right- and left-ear air-conduction hearing thresholds were assessed within each age group using the Wilcoxon signed-rank test. For auditory and cognitive measures, nonparametric methods were used for group comparisons and correlation analyses due to deviations from normality. Differences among the three age groups were examined using the Kruskal-Wallis test, followed by Dunn’s post hoc test with Bonferroni correction. Associations between age and test performance were assessed using Spearman’s rank correlation.

For NST measures, normality and homogeneity of variance were assessed prior to the analyses. Variances were homogeneous across all measures, although minor deviations from normality were observed in a few cases. A 3 × 2 mixed-design analysis of variance (ANOVA) was then performed for each measure, with age group as the between-subjects factor and listening condition as the within-subjects factor. Pairwise comparisons following significant main effects or interactions were performed using the Tukey–Kramer test. Effect sizes were reported as partial eta squared (ηp²).

To examine the associations between NST and psychoacoustic and cognitive abilities, composite psychoacoustic and cognitive indices were calculated. Rather than examining the contribution of each test separately, these indices were intended to provide broader measures of psychoacoustic and cognitive performance by combining tests assessing different abilities within each domain and to reduce the number of statistical comparisons. The psychoacoustic index included GDT, SMRT, and TFS-AF (Cronbach’s α = 0.86), whereas the cognitive index included MoCA, 2-back d′, Stroop effect, and WCST perseverative errors (Cronbach’s α = 0.66). Individual test scores were z-standardized, with the direction of HINT, GDT, Stroop, and WCST scores reversed so that higher scores indicated better performance, and the standardized scores were averaged to obtain each index.

Linear mixed-effects models were fitted separately for each NST measure and predictor (age, PTA_better_, HINT performance, psychoacoustic index, and cognitive index). Models included listening condition, predictor, and their interaction as fixed effects, with a random intercept for participant. Age and the condition-by-age interaction were included as covariates in all models except those examining age itself. In the PTA model, the age coefficient was additionally examined to determine whether age effects on NST were independent of hearing thresholds. Listening condition was effect-coded (clear = −0.5, noise = +0.5), allowing the predictor’s main effect to represent its average association across conditions and the interaction to represent the difference in slopes between conditions. All continuous predictors and NST measures were z-standardized before model fitting, with the latter standardized across both listening conditions. P-values were calculated using Satterthwaite-approximated degrees of freedom and adjusted for multiple comparisons using the Benjamini–Hochberg false discovery rate procedure, separately for main effects and interactions. Sensitivity analyses were performed to assess whether the findings remained consistent after accounting for potential nonlinear age effects (quadratic age term and categorical age group) and, for the psychoacoustic index, additionally controlling for PTA_better_. Model residuals were examined to assess normality and identify potential outliers.

## 3. Results

### 3.1. Auditory and Cognitive Performance

First, associations between age and auditory and cognitive performance were examined. All auditory measures showed significant correlations with age, indicating poorer auditory performance with increasing age. Specifically, age was positively correlated with PTA_better_ (Spearman’s ρ = 0.835), HINT thresholds (ρ = 0.633), and GDT thresholds (ρ = 0.815), and negatively correlated with SMRT (ρ = −0.739) and TFS-AF thresholds (ρ = −0.692; all *p* < 0.001). Associations between age and auditory performance are shown in Fig. 3.

**Fig. 3.**
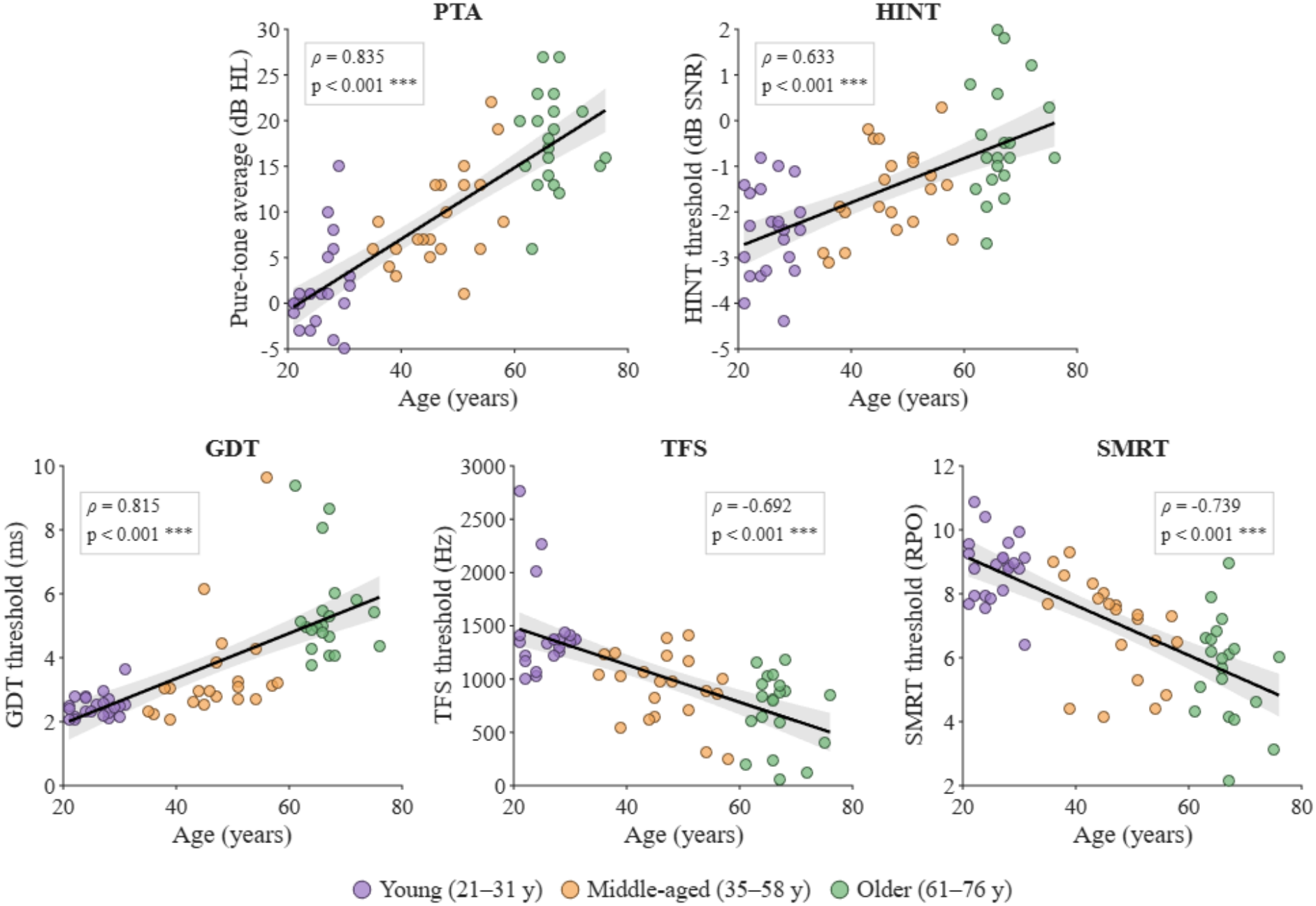
Associations between age and auditory performance measures.

The analysis of cognitive measures revealed that increasing age was associated with lower d′ values in the 2-Back task (Spearman’s ρ = −0.721, *p* < 0.001) and a higher percentage of perseverative errors in the WCST (ρ = 0.315, *p* = 0.012). These findings suggest poorer working memory performance and reduced cognitive flexibility with increasing age. No significant correlation was observed between age and the Stroop effect (ρ = 0.174, *p* = 0.171). Associations between age and cognitive performance are shown in Fig. 4.

**Fig. 4.**
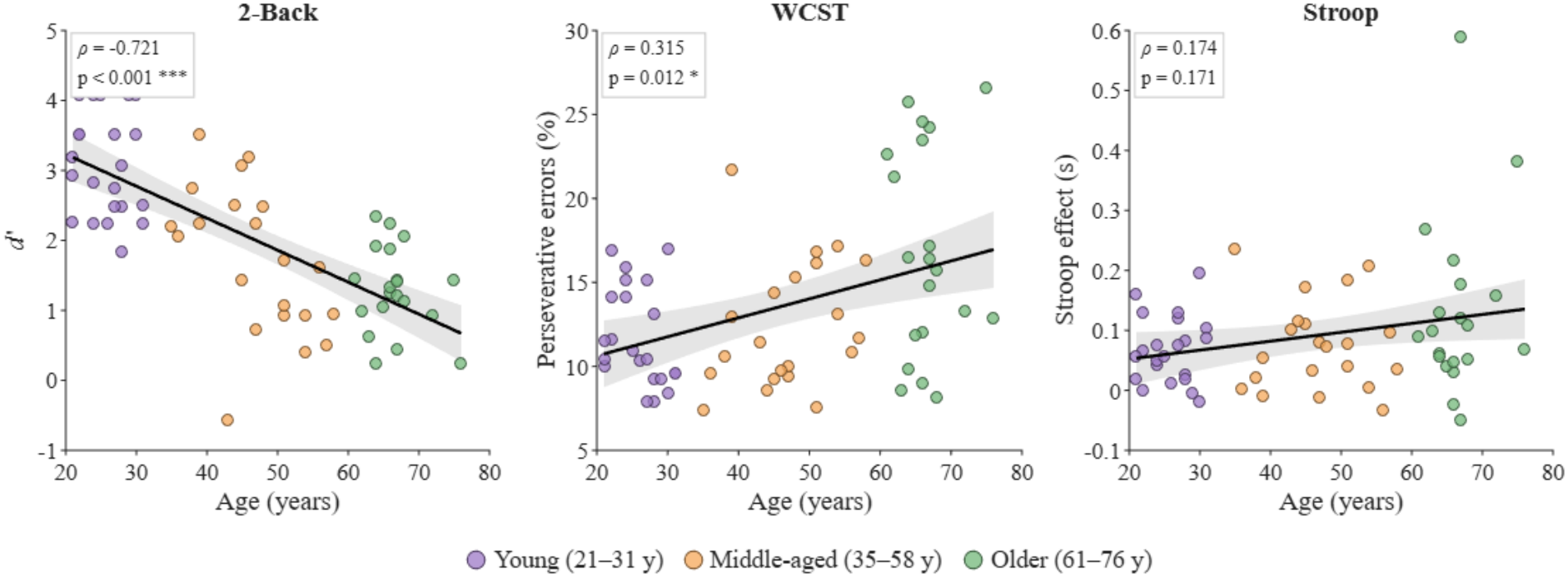
Associations between age and cognitive performance measures.

### 3.2. NST Measures

Grand-average temporal response functions (TRFs) and corresponding scalp topographies for the three age groups under clear and noise conditions are presented in Fig. 5. The effects of age and background noise were examined using P1-N1 and P2-N1 amplitude differences, EEG prediction accuracy, and speech envelope reconstruction accuracy.

#### 3.2.1. P1-N1 Amplitude Differences

Mixed-design ANOVAs revealed a significant main effect of age group on P1-N1 amplitude differences (*F*(2, 59) = 23.713, *p* < 0.001, ηₚ² = 0.446). The main effect of listening condition was not significant (*F*(1, 59) = 1.872, *p* = 0.176, ηₚ² = 0.031), whereas the interaction between age group and listening condition was significant (*F*(2, 59) = 3.739, *p* = 0.030, ηₚ² = 0.112). However, pairwise comparisons revealed no significant differences between the clear and noise conditions within any age group (young: *p* = 0.154; middle-aged: *p* = 0.072; older: *p* = 0.056; Fig. 6A).

#### 3.2.2. P2-N1 Amplitude Differences

A significant main effect of age group was observed for P2–N1 amplitude differences (*F*(2, 59) = 38.853, *p* < 0.001, ηₚ² = 0.568). The main effect of listening condition was also significant (*F*(1, 59) = 113.472, *p* < 0.001, ηₚ² = 0.658), with greater amplitudes in the noise condition than in the clear condition. The interaction between age group and listening condition was not significant (*F*(2, 59) = 1.915, *p* = 0.156, ηₚ² = 0.061). Pairwise comparisons showed significantly greater P2-N1 amplitude differences in the noise condition across all three age groups (all *p* < 0.001; Fig. 6B).

**Fig. 5.**
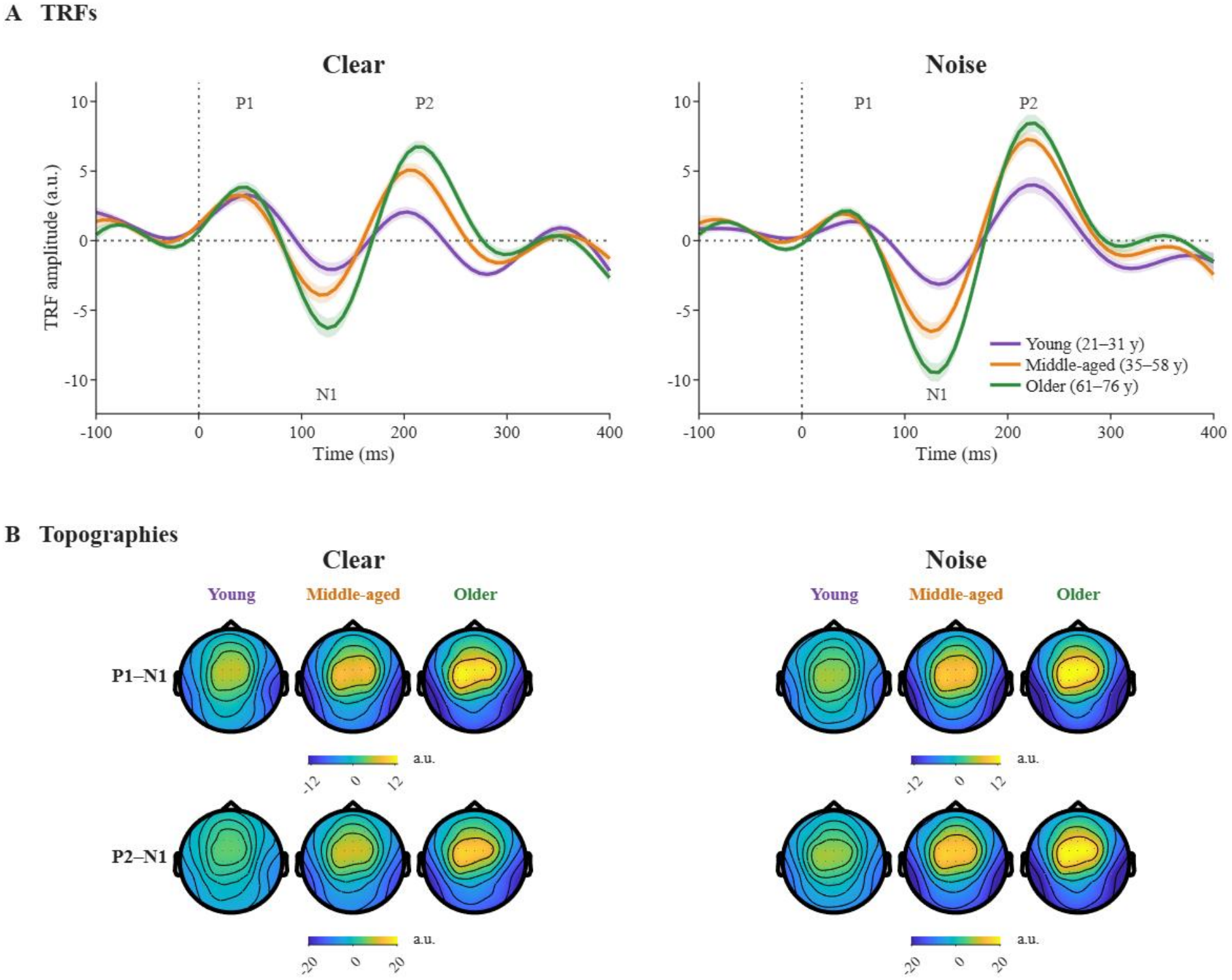
TRFs and scalp topographies across age groups and listening conditions. **A.** Grand-average TRFs for the young, middle-aged, and older groups in the clear and noise conditions. Shaded areas indicate the standard error of the mean (SEM). **B.** Scalp topographies of P1–N1 and P2–N1 amplitude differences for each age group and listening condition.

#### 3.2.3. EEG Prediction Accuracy

EEG prediction accuracy showed a significant main effect of age group (*F*(2, 59) = 26.453, *p* < 0.001, ηₚ² = 0.473). The main effect of listening condition was also significant (*F*(1, 59) = 55.673, *p* < 0.001, ηₚ² = 0.485), with higher prediction accuracy in the noise condition. A significant interaction between age group and listening condition was observed (*F*(2, 59) = 4.798, *p* = 0.012, ηₚ² = 0.140). Pairwise comparisons revealed significantly higher prediction accuracy in the noise condition than in the clear condition for the middle-aged and older groups (both *p* < 0.001), but not for the young group (*p* = 0.076; Fig. 6C).

**Fig. 6.**
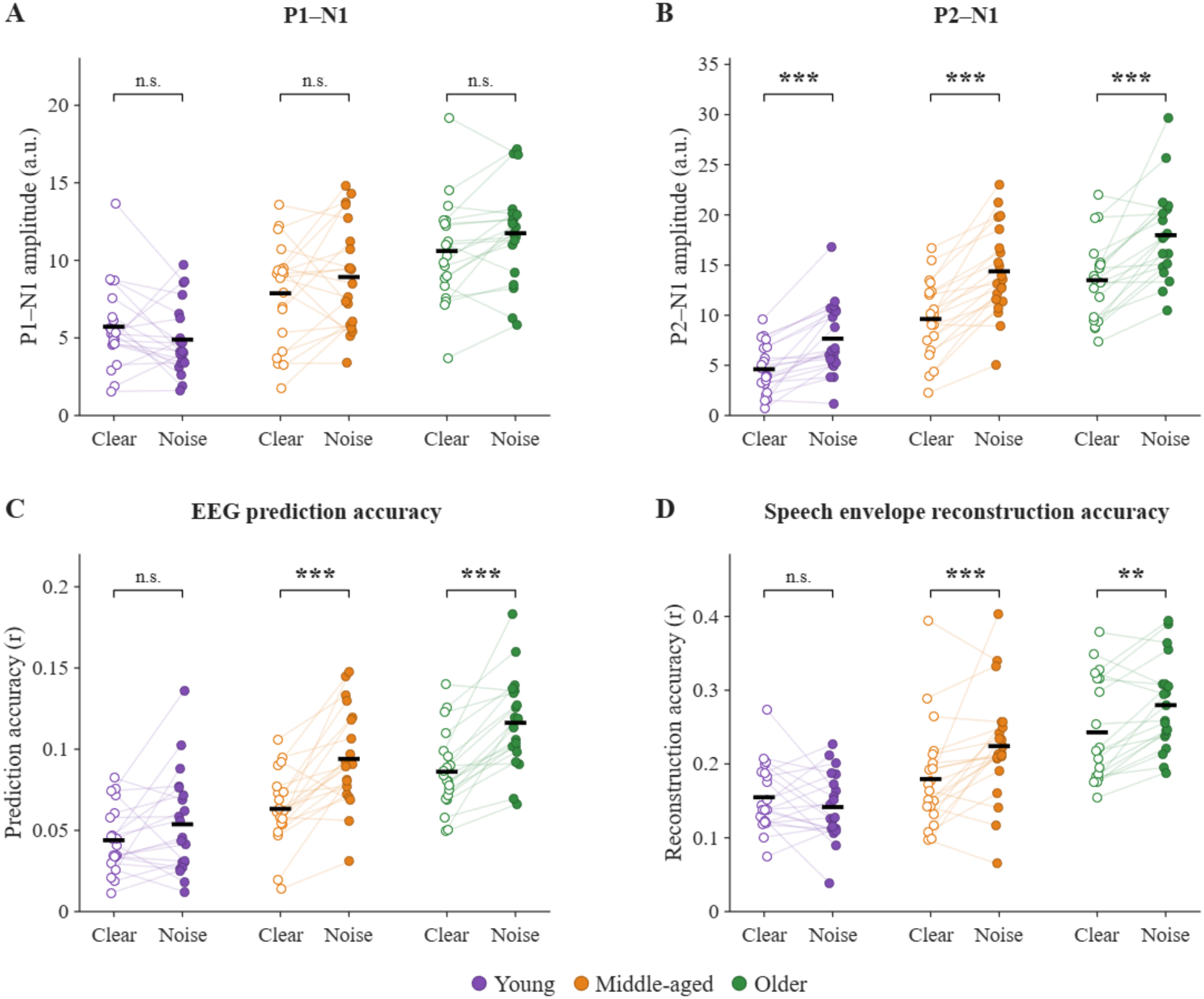
NST in clear and noise conditions across age groups. **A.** P1–N1 and **B.** P2–N1 TRF amplitude differences, **C.** EEG prediction accuracy, and **D.** speech envelope reconstruction accuracy for each age group. Open and filled circles represent individual values in the clear and noise conditions, respectively. Lines connect paired observations, and black horizontal lines indicate group means. Brackets indicate within-group comparisons between listening conditions. \*\**p* < 0.01, \*\*\**p* < 0.001; n.s., not significant.

#### 3.2.4. Speech Envelope Reconstruction Accuracy

Speech envelope reconstruction accuracy also differed significantly across age groups (*F*(2, 59) = 20.716, *p* < 0.001, ηₚ² = 0.413). The main effect of listening condition was significant (*F*(1, 59) = 11.604, *p* = 0.001, ηₚ² = 0.164), with higher reconstruction accuracy in the noise condition. A significant interaction between age group and listening condition was observed (*F*(2, 59) = 7.340, *p* = 0.001, ηₚ² = 0.199). Pairwise comparisons revealed significantly higher reconstruction accuracy in the noise condition than in the clear condition for the middle-aged (*p* < 0.001) and older groups (*p* = 0.003), but not for the young group (*p* = 0.263; Fig. 6D).

### 3.3. Speech Comprehension and Subjective Ratings

Within-group comparisons (Wilcoxon signed-rank tests, Holm-corrected across age groups) showed that the number of correct answers to story comprehension questions decreased significantly in the noise condition only in the middle-aged group (*p* = 0.008), whereas no significant change was observed in the young (*p* = 0.118) or older groups (*p* = 0.124; Fig. 7A).

Subjective ratings indicated that the story was perceived as less intelligible (all *p* < 0.001) and listening as more effortful (all *p* ≤ 0.003) in the noise condition than in the clear condition across all age groups. Self-rated attention did not differ significantly between conditions in any group (young: *p* = 0.159; middle-aged: *p* = 0.609; older: *p* = 0.092; Fig. 7B).

**Fig. 7.**
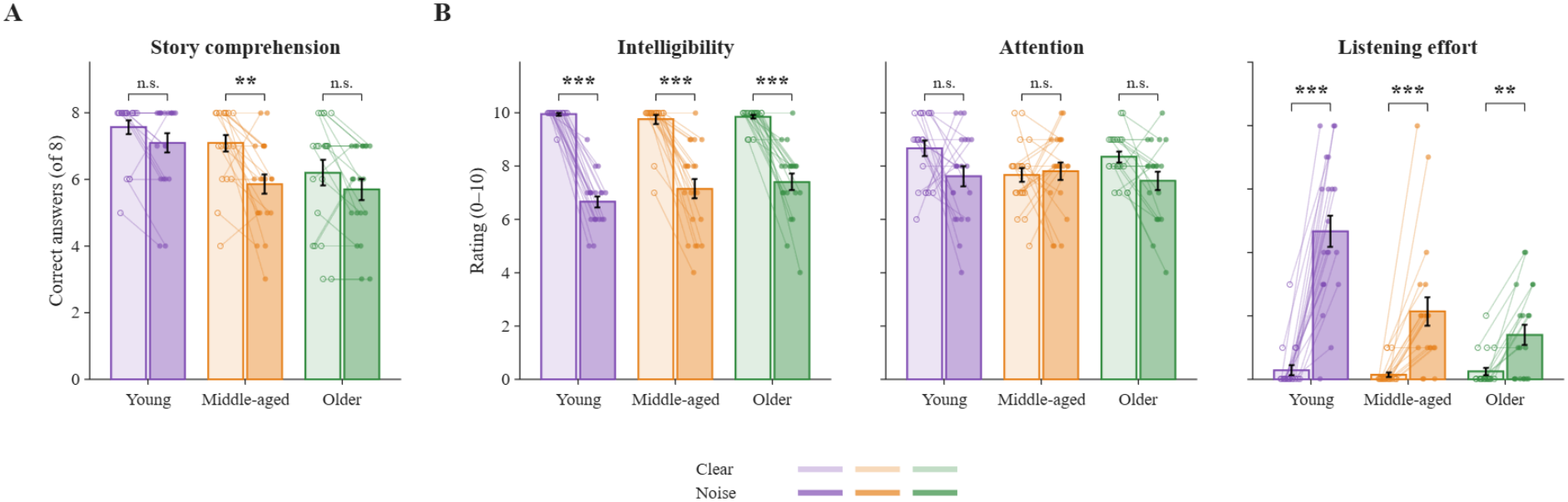
Story comprehension and subjective listening ratings across age groups and listening conditions. **A.** Number of correct answers to story comprehension questions (0–8). **B.** Subjective ratings of intelligibility, attention, and listening effort (0–10). Circles represent individual values, lines connect paired observations, and bars indicate group means with error bars representing the standard error of the mean (SEM). Brackets indicate within-group comparisons between the clear and noise conditions. **p < 0.01, ***p < 0.001; n.s., not significant.

### 3.4. Associations of NST with auditory and cognitive abilities

Linear mixed-effects models revealed significant positive associations between age and all NST measures (β = 0.58–0.65, all *p*_FDR_ < 0.001; Figure 8A). After controlling for age, higher psychoacoustic index scores was associated with larger P1–N1 (β = 0.35, *p*_FDR_ = 0.037) and P2–N1 amplitudes (β = 0.39, *p*_FDR_ = 0.005) and higher forward model accuracy (β = 0.43, *p*_FDR_ = 0.002), whereas the association with backward model accuracy was not statistically significant after FDR correction (β = 0.32, *p*_FDR_ = 0.063; Supplementary Fig. S1). PTA_better_, HINT performance, and the cognitive index were not significantly associated with NST after controlling for age (all *p*_FDR_ > 0.05).

None of the predictors significantly interacted with listening condition (all *p*_FDR_ > 0.05; Figure 1B), providing no evidence that these associations differed between clear and noise conditions. In particular, no significant condition-by-psychoacoustic index interactions were observed for any NST measure (β = 0.11–0.26, all *p*_FDR_ ≥ 0.31; Supplementary Fig. S2).

The associations between the psychoacoustic index and NST measures remained consistent when age was modelled using a quadratic term or categorical age groups. To determine whether these associations were independent of hearing thresholds, PTA_better_ was also included in the models, and the results remained similar. Model residuals showed no extreme values or significant deviations from normality.

To examine whether the age-related increase in NST could be explained by elevated hearing thresholds, additional models were fitted with age and PTA_better_ as predictors. Age remained a significant predictor of all NST measures after controlling for PTA (β = 0.48–0.73, all p ≤ .004), whereas PTA showed no significant associations with NST (all p > .47).

**Fig. 8.**
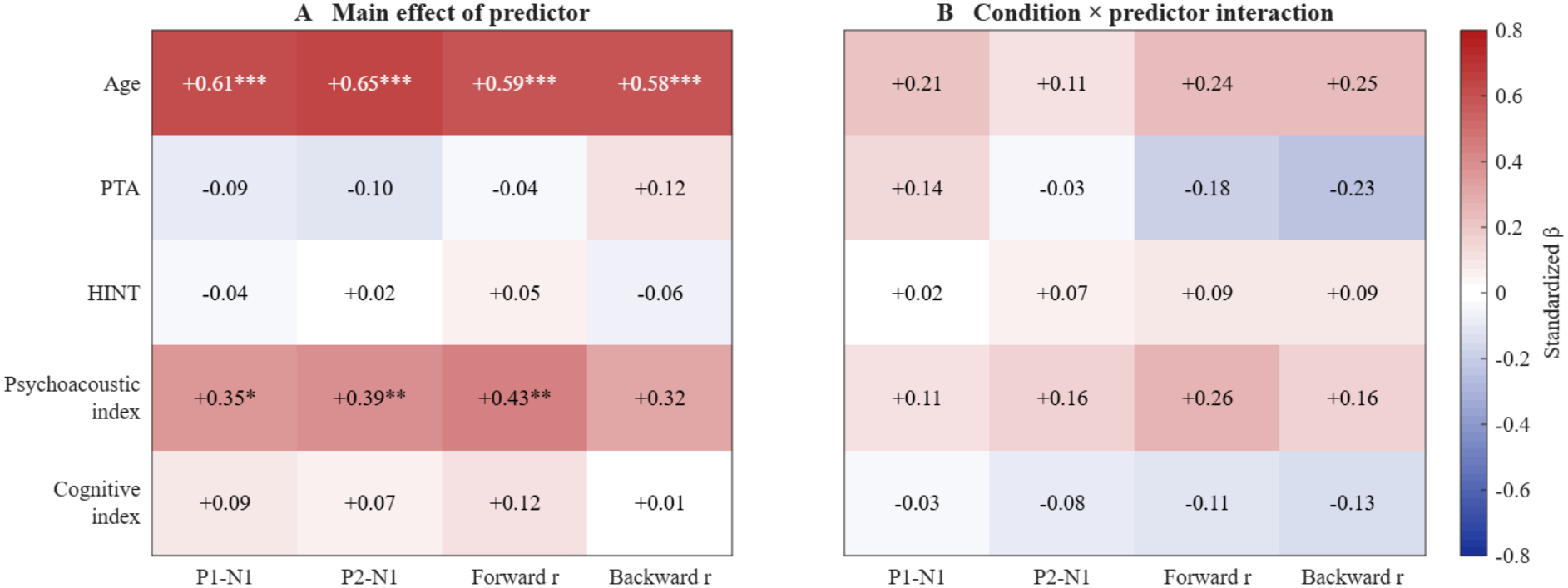
Associations between NST and auditory and cognitive measures. Heatmaps show standardized regression coefficients (β) from linear mixed-effects models for **A.** the main effects of predictors and **B.** condition-by-predictor interactions. Models were adjusted for age and the condition-by-age interaction, except when age was the predictor. Asterisks indicate statistical significance after Benjamini–Hochberg FDR correction (*p* < 0.05, *p* < 0.01, *p* < 0.001).

Given the strong correlation between age and PTA_better_ (Spearman’s ρ = 0.835, *p* < 0.001), a separate analysis examined whether elevated hearing thresholds could account for the age-related increase in NST. After PTA_better_ was included in the models examining the effects of age and listening condition, age remained a significant predictor of all NST measures (β = 0.48–0.73, all *p* ≤ 0.004), whereas PTA_better_ was not significantly associated with any NST measure (all *p* > 0.47).

## 4. Discussion

The current study investigated the effects of auditory and cognitive abilities on NST across a wide age range and under different listening conditions. NST was evaluated using forward (TRFs and EEG prediction accuracy) and backward (speech envelope reconstruction accuracy) models. Overall, NST increased with age across all measures. The effects of background noise varied across NST measures and age groups. Noise increased P2-N1 amplitudes across all age groups, whereas EEG prediction and speech envelope reconstruction accuracy increased in middle-aged and older adults, with no significant changes in younger adults. After controlling for age, higher psychoacoustic index scores were associated with stronger NST across several measures, with no significant differences in these associations between listening conditions. In contrast, the cognitive index showed no significant associations with NST.

### 4.1. NST increases with advancing age

All NST measures increased with age in both listening conditions. This age-related increase is consistent with previous findings and is thought to be associated with several underlying mechanisms (Decruy et al., 2019; Herrmann, 2025; Karunathilake et al., 2023; Panela et al., 2024; Presacco et al., 2016a, 2016b; Zan et al., 2020). One possible mechanism involves an age-related imbalance between excitatory and inhibitory processes. Reduced GABAergic inhibition, resulting from both compensatory changes in response to peripheral auditory decline and age-related changes in central inhibitory mechanisms, may contribute to increased neural activity and stronger cortical responses (Caspary et al., 2008; Dobri & Ross, 2021; Harris et al., 2022; Salvi et al., 2017). Another possible mechanism involves age-related reductions in cortical connectivity, which may lead to more redundant processing of speech information and greater recruitment of additional cortical regions (Brodbeck et al., 2018; Erb & Obleser, 2013; Peelle et al., 2010). Finally, enhanced NST in older adults may reflect less efficient use of cognitive resources and greater effort during speech processing (Desjardins & Doherty, 2013; Gosselin & Gagné, 2011; Presacco et al., 2016a).

In addition, given the strong association between age and PTA in the present sample, it was examined whether the age-related increase in NST could be attributed to elevated hearing thresholds in older adults. When PTA was controlled for, age remained a significant predictor of all NST measures, whereas PTA did not account for any additional variance beyond age. This finding suggests that the age-related enhancement of NST is unlikely to be driven by reduced audibility alone. Previous studies have reported enhanced NST in adults with hearing loss (Gillis, Decruy, et al., 2022; Herrmann, 2025), suggesting that hearing sensitivity may also contribute to individual differences in NST. However, the absence of a significant PTA effect in the present study may partly reflect the fact that most participants had hearing thresholds within clinically normal limits. The contribution of hearing thresholds may be more apparent in samples with a wider range of hearing loss.

### 4.2. Individually adjusted background noise enhances NST, but its effects vary across measures and age groups

Across all age groups, P1-N1 amplitudes did not differ significantly between clear and noise conditions, whereas P2-N1 amplitudes increased significantly in the noise condition. EEG prediction and speech envelope reconstruction accuracy also increased in the noise condition among middle-aged and older adults, but neither measure showed a significant change in younger adults.

Previous studies investigating the effects of background noise on NST have generally reported stronger NST at higher SNRs, where speech intelligibility is also higher (Decruy et al., 2020; Decruy et al., 2019; Van Hirtum et al., 2023; Vanthornhout et al., 2018). However, the relationship between SNR, speech intelligibility, and NST may not be strictly linear. Studies have shown that, under certain conditions, increasing background noise can enhance NST and that better speech intelligibility does not necessarily correspond to stronger NST (He et al., 2025; Herrmann, 2025; Lesenfants et al., 2019; Yasmin et al., 2023). For example, Lesenfants et al. (2019) showed that NST of the speech envelope in the theta band increased from more challenging listening conditions at low SNRs to less challenging conditions at moderate-to-high SNRs, but decreased again in the absence of background noise. Similarly, Yasmin et al. (2023) found that neural responses to the speech envelope were stronger at moderate levels of background masking than in both clear speech and more severely masked conditions. Together, these findings suggest that NST can increase under moderately challenging listening conditions, potentially reflecting greater attentional effort or recruitment of additional cognitive resources when speech becomes more difficult to understand but remains intelligible (He et al., 2025; Yasmin et al., 2023).

However, in the studies discussed above, listening difficulty was manipulated by varying SNR across several levels. Importantly, the same SNR may correspond to different levels of speech intelligibility and impose different listening demands among individuals, especially those in different age groups (Füllgrabe et al., 2015; Pichora-Fuller et al., 2016). In this context, He et al. (2025) suggested that the influence of SNR on NST may be largely indirect, through changes in speech intelligibility and attentional effort. Considering these individual differences and the potential role of speech intelligibility and attentional effort in NST, the present study used individually adjusted SNRs to account for differences in speech-in-noise performance and provide more comparable listening conditions across age groups. The increase in NST observed in the noise condition may therefore be interpreted in line with previous findings, potentially reflecting changes in cognitive resource allocation under challenging but still comprehensible listening conditions. In the present study, reduced story comprehension scores and intelligibility ratings, together with increased listening effort in the noise condition, are consistent with listening conditions that were challenging but still allowed substantial speech comprehension.

The differential effects of background noise on early (P1-N1) and later (P2-N1) TRF components may provide further insight into how NST is affected by challenging listening conditions. While P1-N1 amplitudes remained relatively unchanged, P2-N1 amplitudes increased significantly in the noise condition across all age groups. Previous studies have suggested that later TRF components may be modulated by selective attention and top-down cognitive processes (Fiedler et al., 2019; He et al., 2025; Vanthornhout et al., 2019). The increase in P2-N1 amplitudes may therefore reflect greater involvement of these processes during speech processing in background noise. For EEG prediction and speech envelope reconstruction accuracy, the age-dependent effects of background noise may partly reflect the distinct aspects of neural processing captured by these measures. Previous studies have similarly reported differences in the effects of challenging listening conditions on TRF amplitudes, EEG prediction accuracy, and speech envelope reconstruction accuracy (Chen et al., 2023; Herrmann, 2025; Panela et al., 2024). Moreover, the increase in EEG prediction and speech envelope reconstruction accuracy in the noise condition among middle-aged and older adults, but not younger adults, may reflect greater reliance on cognitive processes to support speech processing with advancing age. However, the greater increase in subjective listening effort among younger adults suggests that perceived listening effort alone may not account for the age-dependent differences in NST responses to background noise. This is consistent with previous findings indicating that subjective listening effort does not fully account for variability in NST (Decruy et al., 2020; Müller et al., 2019; Petersen, 2022).

### 4.3. Behavioural outcomes reflect increased listening difficulty despite relatively preserved speech comprehension

Behavioural outcomes were assessed using story comprehension questions, which evaluated participants’ understanding of the story content, and subjective ratings of perceived intelligibility, attention, and listening effort. Story comprehension performance decreased with advancing age and was generally lower in the noise condition, although the effect of noise reached statistical significance only in the middle-aged group. Subjective ratings indicated that background noise reduced perceived intelligibility and increased listening effort across all age groups, whereas attention remained relatively unchanged. Despite these changes, intelligibility ratings remained above the scale midpoint, and participants across all age groups correctly answered most story comprehension questions in the noise condition. Together, these findings suggest that the individually adjusted SNRs produced challenging but largely intelligible listening conditions, as intended.

Interestingly, subjective ratings indicated that younger adults showed the greatest increase in listening effort in the noise condition, whereas older adults reported a smaller increase, contrary to what might be expected given age-related difficulties in speech perception in noise. This finding may partly reflect differences between the sentence-based HINT procedure used to determine individual SNRs and the demands of continuous story listening. Previous studies have shown that the use of coherent narratives rather than isolated sentences can influence speech intelligibility, particularly in older adults, and that narrative context can reduce listening effort (Herrmann & Johnsrude, 2020; Irsik et al., 2022). These findings raise the possibility that the contextual information available during story listening may have influenced perceived listening effort differently across age groups. In addition, older adults may tend to underestimate their perceived listening effort (Helfer et al., 2017; Larsby et al., 2005), potentially contributing to their lower effort ratings.

Finally, subjective ratings of attention did not differ significantly between listening conditions in any age group. During testing, some participants reported that background noise made it more difficult to focus on the story, while others indicated that they needed to focus more to understand the story in the noise condition. These responses suggest that participants may have interpreted the question differently, with some rating how much they focused and others how difficult it was to focus.

### 4.4. Better psychoacoustic abilities, but not cognitive abilities, are associated with stronger NST after accounting for age

The present study found that better psychoacoustic abilities were associated with stronger NST after accounting for age. Specifically, higher performance on the psychoacoustic index, comprising gap detection, binaural temporal fine structure sensitivity, and spectrotemporal modulation sensitivity, was associated with larger P1–N1 and P2–N1 amplitudes and greater EEG prediction accuracy. This finding is particularly notable because, both in our sample and in previous studies, older listeners showed poorer psychoacoustic performance (Füllgrabe et al., 2015; Kumar & Sangamanatha, 2011; Nambi et al., 2016) yet stronger NST (Herrmann, 2025; Karunathilake et al., 2023; Presacco et al., 2016a, 2016b). These contrasting patterns suggest that increases in NST associated with ageing and those associated with better psychoacoustic abilities may reflect different underlying processes. Furthermore, the relationships between psychoacoustic abilities and NST did not differ significantly between clear and noise conditions, suggesting that they may reflect general auditory processing abilities relevant to NST across listening conditions rather than processes specifically involved in coping with background noise.

Previous research provides a possible explanation for the relationship between psychoacoustic abilities and NST. Although NST is commonly measured using the speech envelope, cortical envelope tracking may reflect the combined neural representation of multiple acoustic features of speech rather than the envelope alone (Ding & Simon, 2014). Supporting the importance of acoustic processing in NST, Prinsloo and Lalor (2022) showed that cortical envelope tracking predominantly reflects acoustic processing, while also capturing contributions from speech-specific processing. Importantly, this acoustic contribution may extend beyond the envelope itself, as Ding et al. (2014) demonstrated that degrading the spectrotemporal fine structure of speech can alter cortical tracking even when the envelope is preserved. Although these studies examined the acoustic properties of speech rather than individual auditory abilities, their findings suggest that the processing of acoustic information beyond the envelope itself may contribute to NST. In this context, listeners with better psychoacoustic abilities may be more effective at processing multiple acoustic cues, which may in turn strengthen the cortical tracking of the speech envelope across listening conditions. These associations should, however, be interpreted in terms of overall psychoacoustic performance rather than any single auditory ability, as the psychoacoustic index combined measures of temporal and spectral processing.

Notably, after accounting for age, psychoacoustic abilities were associated with NST, whereas PTA and HINT performance showed no significant associations. These differences may reflect the distinct aspects of auditory function assessed by each measure. PTA primarily reflects hearing sensitivity and provides limited information about how effectively acoustic information is processed above threshold (Füllgrabe et al., 2015). HINT performance, on the other hand, reflects the combined influence of auditory processing and higher-level cognitive processes on speech understanding in noise (Benzaquén et al., 2025; Dryden et al., 2017). In contrast, the psychoacoustic tasks used in this study more specifically assess the ability to process temporal and spectral acoustic information, which may be particularly relevant to NST. Methodological factors may also have contributed to the absence of significant associations with PTA and HINT. The restricted range of hearing thresholds in the present sample may have made an association with PTA more difficult to detect. Similarly, the individual adjustment of SNR based on HINT thresholds may have reduced the extent to which differences in speech-in-noise ability were reflected in NST during the noise condition. Together, these findings suggest that individual differences in NST may be related to specific aspects of suprathreshold auditory processing that are not fully captured by hearing sensitivity or overall speech-in-noise performance.

Unlike psychoacoustic abilities, cognitive abilities showed no significant association with NST after accounting for age. Previous studies have reported mixed findings regarding the relationship between cognitive abilities and NST. Presacco et al. (2016a) found that poorer executive function was associated with higher NST in older adults. Similarly, Decruy et al. (2019) found that poorer inhibitory control was associated with stronger envelope tracking, whereas the relationship between working memory and envelope tracking varied depending on masker type. Kurthen et al. (2021), however, found no significant association between working memory and TRF amplitudes, although selective attention was associated with later TRF responses, with the direction of this association varying depending on the listening condition. Using a different approach, Bolt and Giroud (2024) similarly found no significant differences in NST measures between older adults with higher and lower cognitive performance. Together, these findings suggest that associations between cognitive abilities and NST may depend on the specific cognitive function assessed and the listening conditions rather than reflecting a consistent relationship across tasks.

One possible explanation for the absence of an association between cognitive abilities and NST is that the tests used in the present study may not directly reflect the cognitive processes engaged during continuous speech listening. These tests primarily involved non-auditory tasks, and the cognitive processes they assessed may differ from those recruited during auditory speech processing. Furthermore, the extent to which cognitive processes are recruited during listening may depend on listening demands, with greater reliance on cognitive resources when speech becomes difficult to process (Peelle, 2018; Pichora-Fuller et al., 2016). The type of masker may be particularly relevant in this regard. The stationary noise used in the present study primarily produced energetic masking, whereas informational masking may place additional demands on cognitive processes involved in selecting target speech and suppressing irrelevant information (Shinn-Cunningham, 2008; Stenbäck et al., 2022; Zhang et al., 2016). Although participants reported greater listening effort in the noise condition, these specific cognitive demands may have been less prominent in the present study, potentially limiting the extent to which individual differences in cognitive abilities were reflected in NST.

### 4.5. Limitations and future directions

Several limitations should be considered when interpreting the present findings. First, NST was examined at a single individually adjusted SNR using stationary speech-shaped noise. Although this approach aimed to achieve comparable levels of speech intelligibility across listeners, it limited the examination of NST across different levels of listening difficulty and masker types. Future studies incorporating multiple SNR levels and different maskers could help clarify how the relationships between auditory and cognitive abilities and NST vary across listening conditions.

Second, although subjective ratings indicated greater listening effort in the noise condition, these ratings do not provide a direct measure of the attentional and cognitive processes engaged during speech listening. Consequently, the mechanisms underlying the observed enhancement of NST remain uncertain. Combining NST with physiological measures of listening effort, such as pupillometry, and behavioral measures, such as dual-task performance, could help clarify how changes in neural tracking relate to listening effort and cognitive resource allocation.

Third, the cognitive assessments used in the present study primarily involved non-auditory tasks. Future studies incorporating tasks more closely aligned with the cognitive demands of speech listening could help clarify the relationship between cognitive abilities and NST.

Finally, the present study focused on neural tracking of the speech envelope, which represents only one aspect of the neural processing of continuous speech. Examining neural tracking of phonemic, lexical, and semantic features could provide a more comprehensive understanding of how auditory and cognitive abilities relate to different stages of speech processing. In particular, higher-level linguistic representations may reveal associations with cognitive abilities that were not evident in envelope-based NST measures.

The present findings demonstrate that the effects of background noise on NST vary across age groups and NST measures, highlighting the need for caution when interpreting noise-related changes in NST. The findings also emphasize the importance of individual auditory abilities in explaining variability in NST. Extending these investigations to clinical populations, including individuals with hearing loss, particularly hearing aid and cochlear implant users, may contribute to a better understanding of the processes that influence speech processing in these populations. A better understanding of the factors that contribute to variability in NST may be particularly important when evaluating its potential clinical applications.

## Author Contributions

EA: Conceptualization, Formal analysis, Investigation, Methodology, Visualization, Writing - original draft, Writing - review & editing. MH: Conceptualization, Formal analysis, Investigation, Methodology, Writing - review & editing. GG: Formal analysis, Investigation, Writing - review & editing. SA: Conceptualization, Methodology, Supervision, Writing - review & editing.

## Acknowledgements

This study was conducted at the Ankara University Brain Research Center (AÜBAUM) and supported by the Ankara University Scientific Research Projects Coordination Unit (BAP; Project No: TDK-2025-4017). The first author received financial support from the Scientific and Technological Research Council of Türkiye (TÜBİTAK), Directorate of Science Fellowships and Grant Programmes (BİDEB), under the 2211-A National Graduate Scholarship Programme.

## Data sharing

The data will be made available upon request.

## Supplementary Materials

**Supplementary Fig. S1.**
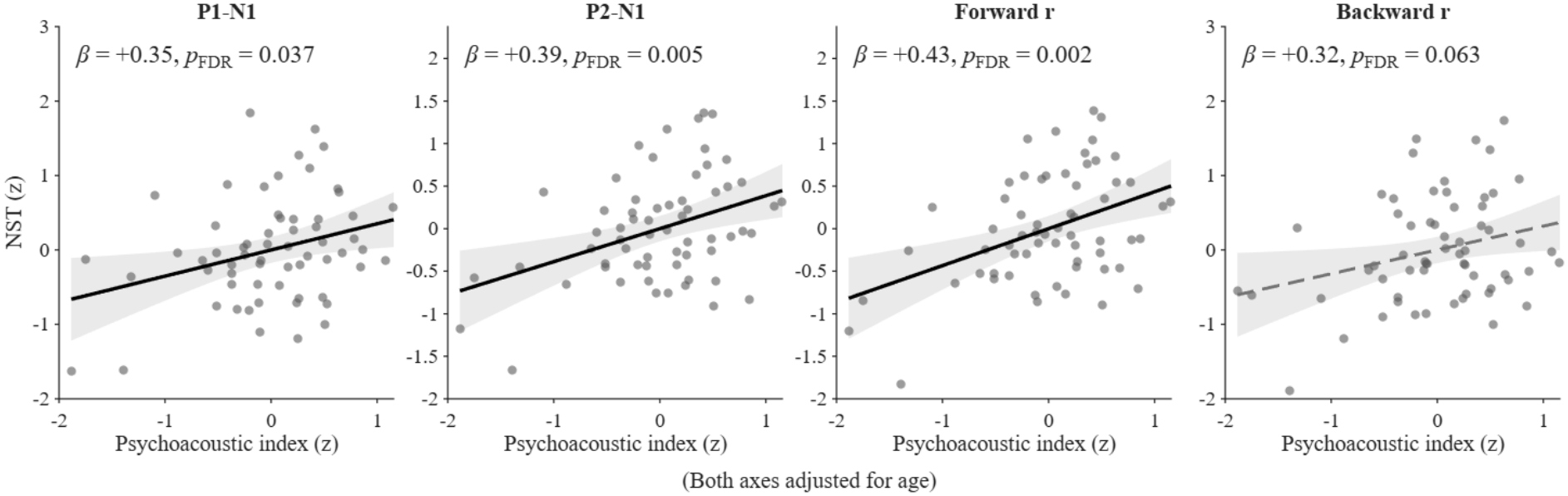
Associations between psychoacoustic performance and NST after controlling for age. Scatterplots show the relationships between the psychoacoustic index and four NST measures: P1–N1 amplitude, P2–N1 amplitude, forward prediction accuracy (r), and backward reconstruction accuracy (r). Data points represent participant means across listening conditions; both axes show age-adjusted, standardized values. Solid lines indicate significant associations (*p*_FDR_ < 0.05), whereas the dashed line indicates a nonsignificant association; shaded areas represent 95% confidence intervals. Standardized coefficients (β) and FDR-adjusted *p* values reflect the main effect of the psychoacoustic index in linear mixed-effects models.

**Supplementary Fig. S2.**
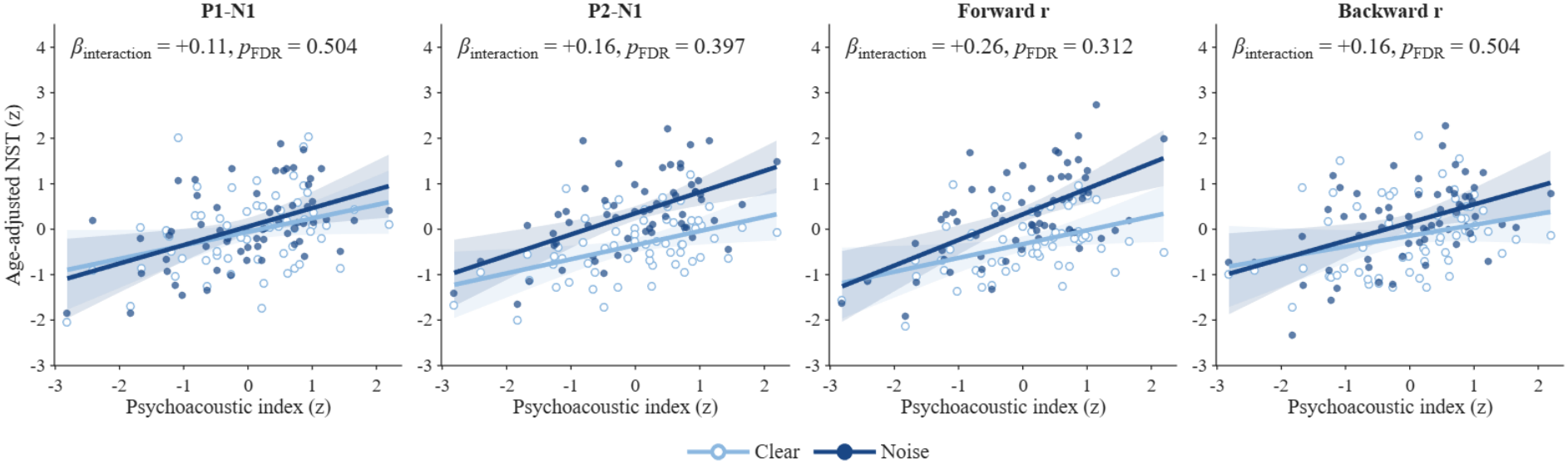
Condition-specific associations between psychoacoustic performance and NST. Scatterplots show the relationships between the psychoacoustic index and four NST measures in the clear (open circles, light blue) and noise (filled circles, dark blue) conditions: P1-N1 amplitude, P2-N1 amplitude, forward prediction accuracy (r), and backward reconstruction accuracy (r). NST values are age-adjusted and standardized. Lines and shaded areas represent condition-specific slopes and their 95% confidence intervals, derived from linear mixed-effects models at mean age. Standardized coefficients (β) and FDR-adjusted *p* values refer to the condition × psychoacoustic index interaction, representing the difference in slopes between the noise and clear conditions.

